# Molecular basis of biofilm formation by the human oral pathogen *Treponema denticola*

**DOI:** 10.64898/2026.12.01.770184

**Authors:** Bindusmita Paul, Ananya Padmakumar, Luca Troman, Matthew D. Johnson, J Christopher Fenno, M. Paula Goetting-Minesky, Eric C. Reynolds, Paul D. Veith, Debnath Ghosal

## Abstract

Many bacteria, including human oral pathogen *Treponema denticola,* form structured biofilms that underlie chronic infections by conferring resilience to antibiotics and host defences, yet the ultrastructural principles governing biofilm assembly and maturation remain poorly understood. Using an integrated, cross-scale approach combining CLSM-FISH, cryo-electron tomography (cryo-ET), and subtomogram averaging (STA), we show that *T. denticola* undergoes striking morphological transitions from spiral-shaped planktonic cells to densely packed, intertwined architectures in biofilms. Cryo-ET revealed extensive remodelling of periplasmic flagella during biofilm formation, and STA resolved two distinct flagellar filament architectures corresponding to thick, sheathed and thin filament states. Within biofilms, thin flagellar filaments predominated and were mostly associated with outer membrane protrusions, mediating cell–cell contacts. Together, these findings reveal previously unrecognized architectural features of *T. denticola* biofilms and demonstrate how dynamic repurposing of a canonical motility apparatus can drive multicellular organization, providing fundamental insights into the structural basis of bacterial biofilm formation and persistence.

## Introduction

In natural environments, biofilms represent the predominant mode of existence for most bacteria, fungi, and archaea, which form highly organized and structured microbial communities^1–3^. Within these biofilms, cells adhere to each other and to biotic and/or abiotic surfaces, becoming embedded in self-produced extracellular polymeric substances (EPS)^4,5^. The EPS matrix serves as a protective barrier, fostering a stable microenvironment that supports collective microbial survival, resilience and persistence^6^.

Biofilm formation has significant implications for human health and is associated with a wide range of infections, including chronic wounds, cystic fibrosis, infective endocarditis, medical device-related infections, urinary tract infections, and periodontitis^7–10^. Although combination of optical microscopy and complementary methods have provided insights into overall architectures and proteins required for biofilm formation^11–13^, the ultrastructural organization of cells and the mechanisms underlying cellular tethering within biofilms remain poorly understood. To date, only a limited number of studies have visualized microbial biofilms in their native hydrated state using high-resolution imaging approaches^14,15^, leaving fundamental aspects of biofilm organization largely unresolved.

In the oral cavity, the microbiome comprises up to approximately 700 bacterial species. In oral health (eubiosis), the commensal species typically coexist as biofilms in a symbiotic relationship with the host^16^. However, under conditions of chronic inflammation, microbial diversity expands, marked by the emergence of proteolytic, Gram-negative species. These shifts drive the formation of dysbiotic biofilms, contributing to diseases such as periodontitis, and other oral and related systemic disorders^10,17^.

*Treponema denticola,* one of the cornerstone periodontal pathogens, forms synergistic, polymicrobial biofilms with other non-motile, Gram-negative, proteolytic bacteria, including *Porphyromonas gingivalis* and *Tannerella forsythia*, thereby contributing to the complexity and severity of periodontal infections and related systemic diseases^18^. The ability of *T. denticola* to switch from sessile to motile form and escape from the subgingival plaque biofilm to invade the surrounding tissue is considered a key virulence factor of the pathogen^19^.

*T. denticola* is a pathogenic spirochete that employs various strategies to initiate colonization, including the use of cell surface-exposed adhesins (e.g., major sheath protein (Msp)) and effector proteins (e.g., dentilisin) to adhere to other cells and components of the extracellular matrix within the subgingival microenvironment^20,21^. Unlike exoflagellated bacteria, *T. denticola* and other spirochetes possess periplasmic flagella that confer motility in highly viscous environments^22^, facilitating invasion of oral epithelial tissues and contributing to virulence^23^. Similar to other spirochetes, the *T. denticola* flagellum is suggested to have two layers: an inner core and an outer sheath^22^.

Here, we used optical microscopy to visualize development and maturation of three-dimensional *T. denticola* biofilms and combined this with high-resolution cryo-electron tomography (cryo-ET), cryo-focused ion beam (cryo-FIB) milling and subtomogram averaging (STA) to characterize the ultrastructural details of their architecture in their native, hydrated state. This multiscale approach revealed previously unrecognized biofilm architectures and extensive cellular remodeling accompanying the transition from planktonic to sessile state. Importantly, we identified pronounced structural rearrangements of the periplasmic flagella associated with biofilm formation, providing new insights into the molecular basis of biofilm organization in this important periodontal pathogen.

## Results

### Adaptive changes to cellular organization and morphology during *T. denticola* biofilm formation

To investigate the three-dimensional (3D) spatial organization of *T. denticola* biofilms, cells were grown for 72 h in a flow cell system (Figure S1A) designed to mimic the flow of gingival crevicular fluid over subgingival dental plaque where *T. denticola* is found in planktonic and/or biofilm state. This customized setup facilitates the removal of any unattached cells, promoting the formation of a stable biofilm on the substratum surface. Subsequently, to assess the biofilm growth and architecture, samples were imaged at three time points (24 h, 48 h and 72 h) using fluorescence *in situ* hybridization (FISH) and confocal laser scanning microscopy (CLSM) (Figures 1A-C, S1B-D).

**Figure 1.**
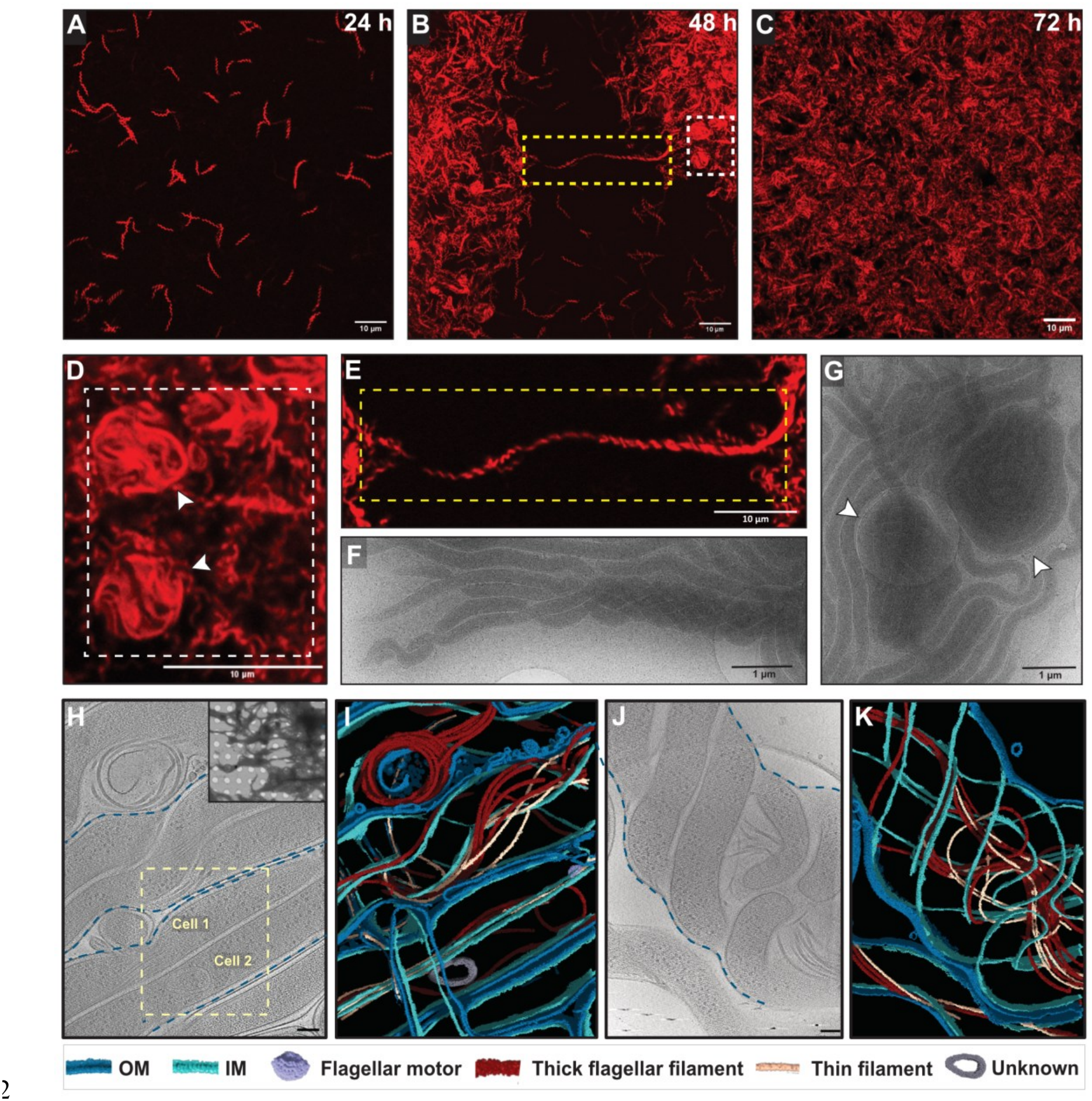
Structural organization of *T. denticola* biofilm. (A-C) CLSM-FISH analysis of *T. denticola* biofilm development, showing biofilm growth on a customized flow cell surface at different time points (24, 48 and 72 h). (D) Enlarged view of the white dotted area in (B), showing the presence of round bodies (white arrowheads) within the biofilm. (E) Enlarged view of the yellow dotted area in (B), showing multiple twisted and elongated *T. denticola* cells connecting cell clusters. (F-G) 2D projection TEM images of *T. denticola* twisted cells (F) and the round bodies (white arrowheads) (G). (H) Tomographic slice displaying protoplasts from multiple cells twisted within a single OM (blue dotted outline). Inset, image of the *T. denticola* biofilm on an EM grid. (I) Segmented 3D volume of (H). (J) Tomographic slice of *T. denticola* biofilm showing two parallel protoplasts enclosed by a single OM (blue dotted outline). Yellow dotted box highlights protoplasts from two different cells (cell 1 and cell 2) enclosed under single OM. (K) 3D Segmented volume of (J), showing bacterial protoplasts, outer membrane (blue), inner membrane (cyan), two distinct flagellar filaments – thin filaments (cream) and thick flagellar filaments (red) and an unknown structure (grey, mesosome-like, Figure S3). H, J scale bar: 100 nm.

At 24 h, *T. denticola* cells appeared to initiate surface attachment in localized regions, marking the initial phase of biofilm formation (Figures 1A, S1B). By 48 h, a thin film covered approximately 38.3 ± 1.4% of the substratum surface, exhibiting spider web-like architecture, with individual clusters connected by sparse *T. denticola* cells (Figures 1B, S1B-C). After 72 h, the biofilm showed increased confluency (87.0 ± 2.1%) with reduced cell clusters, indicating maturation (Figures 1C, S1B-C, Movie S1). Z-stack analysis of the biofilm (n=10) revealed an average (mean) thickness of 13 µm and 30 µm over 48 h and 72 h, respectively (Figure S1D). Closer inspection of biofilms at different timepoints revealed time-dependent shifts in cellular morphologies and cell-cell interactions within developing biofilms. At 48 h, *T. denticola* cells displayed elongated and braided assemblies, connecting neighboring cell clusters (Figures 1B and 1E), however, by 72 h, those elongated assemblies were no longer visible (Figure 1C). Similar braid-like arrangements of *T. denticola* cells were also observed in patient-derived biofilm samples from individuals with periodontitis (Figure S2), suggesting that this architecture is not restricted to the *in vitro* reconstituted biofilms. It is possible that this temporal elongation promotes early intercellular contacts and knits discrete web-like clusters into a cohesive biofilm network. Previous studies have shown that spirochetes often enter stationary-phase dormancy by forming spherical, non-motile “round bodies”, in which a folded protoplast is encased by the outer membrane (OM)^24,25^. We observed many such round bodies within *T. denticola* biofilms at both 48 and 72 h (Figures 1B and 1D). The ability of *T. denticola* to toggle between elongated assemblies and dormant round bodies underscores its pleomorphic versatility and complex biofilm architecture.

### Cryo-ET imaging of *T. denticola* biofilms revealed unique 3D organization and ultrastructural details

To elucidate the ultrastructural details of pleomorphic *T. denticola* assemblages within the biofilm environment, we used cryo-ET to image 48 h and 72 h biofilms (Figures 1F-K). At 48 h, the relatively thinner peripheral regions of the biofilm enabled direct cryo-ET imaging, providing a broader view of the cellular organization, whereas thicker biofilm regions were subjected to cryo-FIB milling to examine structures within the biofilm matrix. Several 2D projection images (Figure 1F-G) and 3D tilt series (Figure 1H, J) were acquired across different regions to generate a high-resolution overview of the distinct biofilm assemblies. To enhance visualization and interpretation of tomograms, we employed neural network-based 3D segmentation, which enabled rendering of cellular networks and cell-cell interactions in 3D (Figures 1H-K, Movie S2-3).

Planktonic *T. denticola* cells exhibit a characteristic spiral morphology, with a single protoplast (cytoplasmic content enclosed by inner membrane) within an OM (Figure S3). In contrast, cryo-EM projection images and cryo-ET of 48 h biofilms revealed a unique elongated assembly, where multiple *T. denticola* protoplasts were intricately twisted together and enclosed within a single OM (Figures 1F, 1H-I, Movie S2). The braided assembly had flared ends and were seen connecting multiple cell clusters. In some instances, multiple *T. denticola* protoplasts encased within a shared OM were also observed in parallel non-twisted bundles (Figures 1J-K, Movie S3). Low magnification cryo-EM images of biofilms showed end-to-end chains of partially overlapped *T. denticola* protoplasts encased within the same OM (Figure S4). To our knowledge, this is the first report of such braided assembly in bacterial biofilms. Our cryo-EM imaging also confirmed the presence of round bodies consistent with the CLSM-FISH observations (Figure 1G). These compact structures appeared as tightly coiled yarn-like protoplasts encased within an OM (Figures 1G and S5A). Some appeared partially wound (Figure S5A), potentially representing intermediate stages in the transition between vegetative and motile forms.

Analysis of cryo-FIB-milled lamellae from thicker (∼30 μm) regions of the biofilm provided direct visualization of the cellular organization within the biofilm core (Figure 2). Cryo-ET revealed densely packed and intertwined *T. denticola* cells embedded within a dense and heterogeneous 3D biofilm matrix in which intercellular spaces were densely populated by outer membrane vesicles (OMVs) of varying sizes, as well as other unidentified cellular components (Figures 2F-G, yellow arrowheads). Complex morphological arrangements, including OM-enclosed filaments and braid-like assemblies, were also observed within the thicker regions (Figure 2B-E), demonstrating that these structures were abundant across different regions of the biofilms. Within the biofilms, we also observed several mesosome-like structures (n=25) within the cytoplasmic regions of these fused cells (Figures 1K, grey unknown structure, S5B-E). These structures were not seen in planktonic cells (n=20).

**Figure 2.**
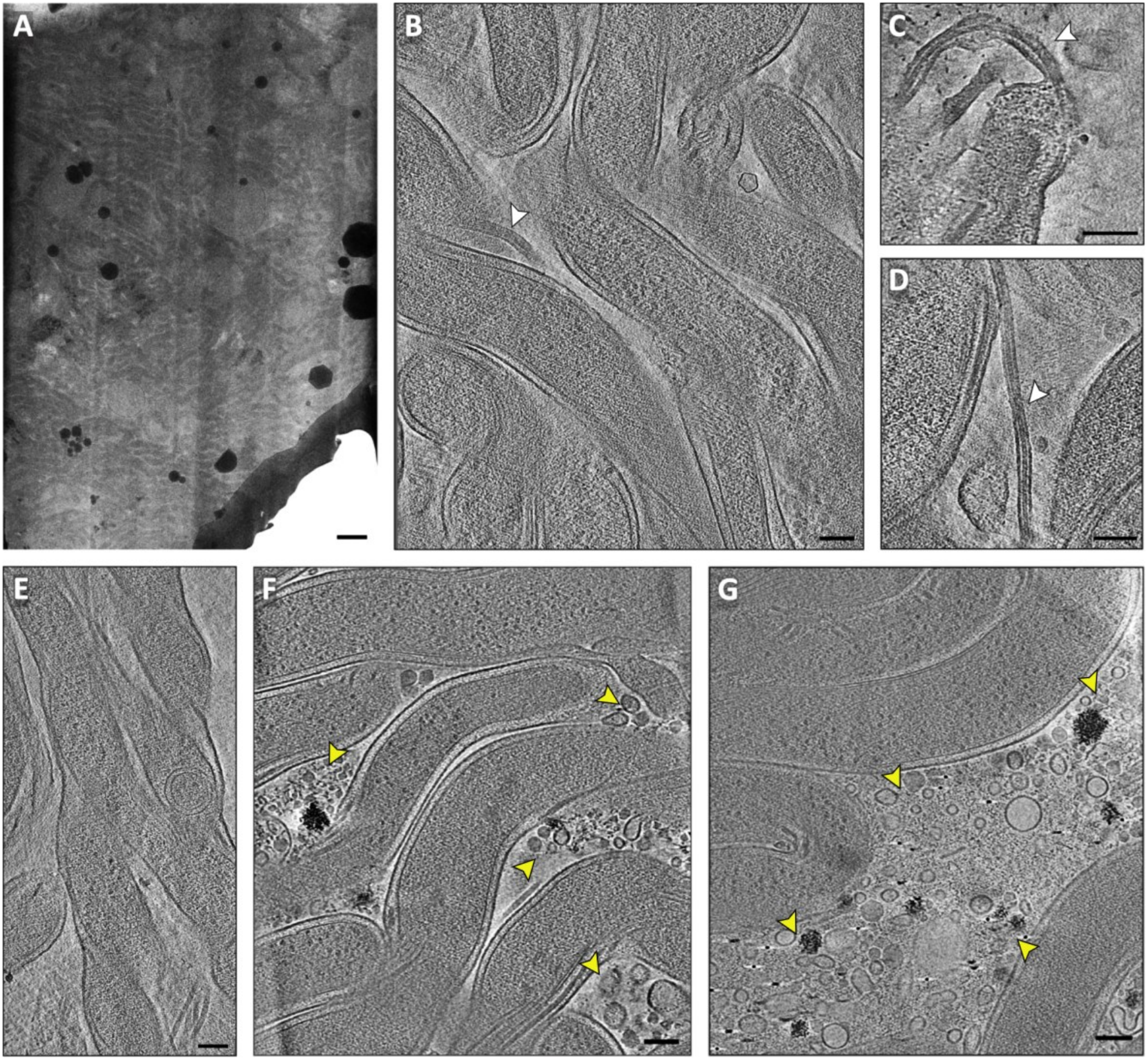
Intertwined cellular organization within thick *T. denticola* biofilms. (A) 2D projection image of a lamella generated from a thick biofilm region. (B) Representative tomographic slice showing, intertwined *T. denticola* cells within the biofilm matrix along with the presence of OM encased filament (white arrowhead). (C-D) Two more examples of the OM encased filament within the matrix (white arrowhead). (E) Braid-like cellular assemblies within the thick biofilm. (F-G) Interstitial spaces within the biofilm containing OMVs and other extracellular material (yellow arrowheads). Scale bar (A): 2 µm; (B-G): 100 nm.

### Structural remodeling of flagellar filaments drives intercellular connections within biofilms

Earlier studies have shown that planktonic *T. denticola* possesses 2–3 periplasmic flagella per cell, anchored at the cell poles via inner membrane (IM) embedded flagellar motors, and that these flagella exhibit both thick (sheathed) and thin (unsheathed) filament morphologies^26,27^(Figure S3). Consistently, we also observed thick flagellar filaments (18 nm wide) and, more rarely, thin flagellar filaments (10 nm wide). In contrast to planktonic state, we noticed a marked increase in the abundance of thin flagellar filaments in biofilms (Figures 3A-C).

**Figure 3.**
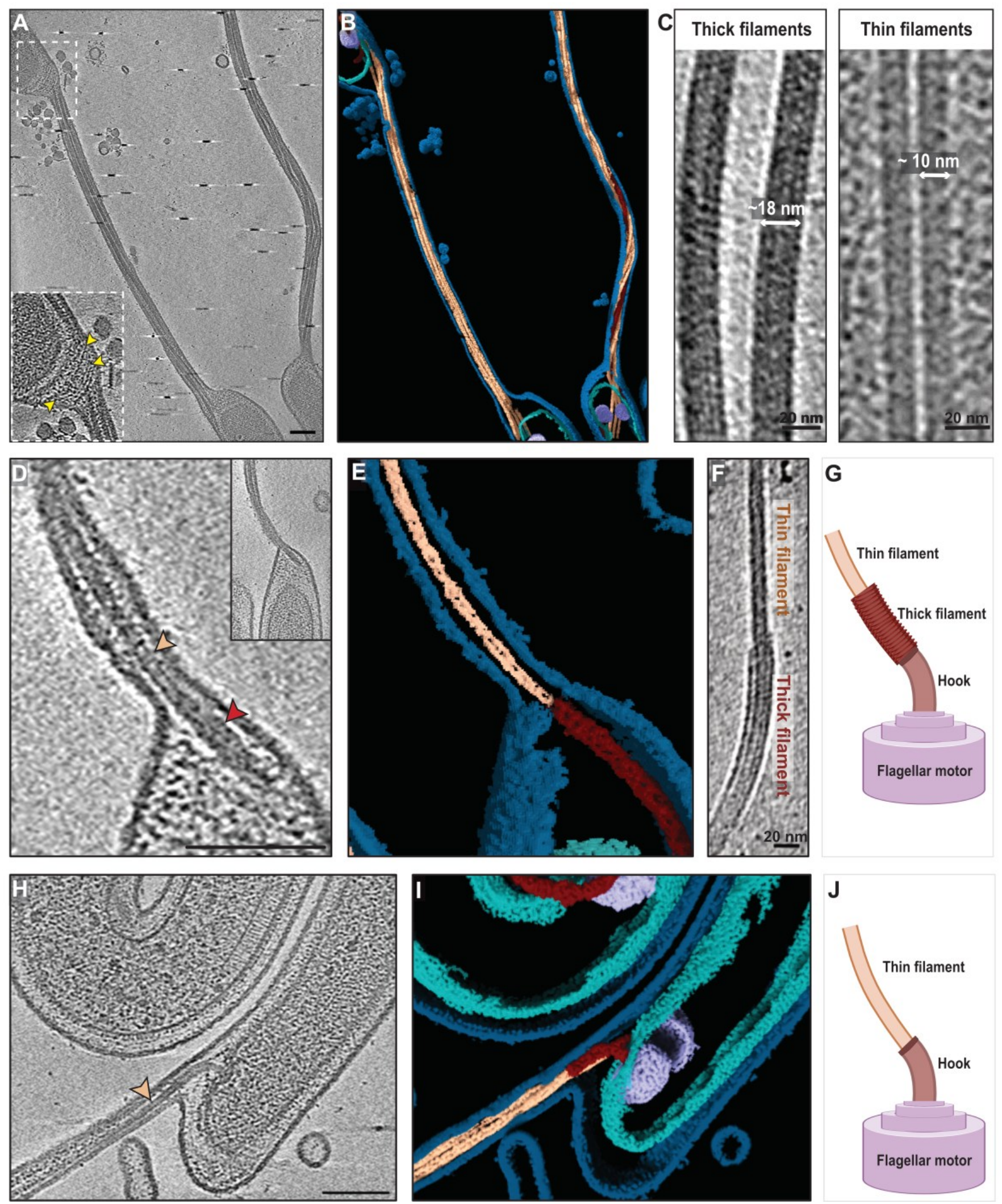
Flagellar filaments mediate cell-cell contacts within the *T. denticola* biofilm. (A) Representative tomographic slice showing OM protrusion, encasing multiple thin filaments, mediating cell-cell contact in the biofilm. Inset, magnified view of proteinaceous striations (yellow arrowhead) at the cell pole. (B) Segmented 3D volume of (A), highlighting the predominance of thin filaments (cream) traversing through the OM protrusion. (C) Tomographic slices showing two distinct conformations of the *T. denticola* flagellar filament, with thicknesses of 18 nm for the thick filament and 10 nm for the thin filament. (D) Tomographic slice illustrating thick flagellar filament (red arrowhead) just before exiting the cell, transitioning to thin filaments (cream arrowhead). Inset, shows a zoomed-out view of the same region. (E) Segmentation of 3D volume of (D) for better visualization. Thick flagellar filament (red) transitions to thin flagellar filament (cream). (F) Tomographic slice showing a clearer view of the thick to thin flagellar filament transition. (G) Schematic depicting flagellar thick and thin filament connection to flagellar motor via flagellar hook. (H) Tomographic slice showing flagellar thin filaments (cream arrowhead) emerging from the flagellar hook connected to the flagellar motor. (I) Segmentation of the 3D volume of (H) for better visualization. Bacterial outer membrane (blue), inner membrane (cyan), flagellar motor (violet), hook (red), thin filament (cream). (J) Schematic illustrating the emergence of thin flagellar filaments from the flagellar motor via the flagellar hook. A, D, H scale bar: 100 nm.

Within biofilms, several OM protrusions were observed encapsulating multiple thin flagellar filaments (Figure 3, S6). These protrusions frequently bridged neighboring *T. denticola* cells across adjacent clusters, suggesting a role in the establishment and stabilization of biofilms (Figures 3A-B, Movie S4). Most protrusions originated from the cell poles, and in some cases, the bases of these filaments were surrounded by a proteinaceous scaffold exhibiting periodic repeats (Figure 3A inset). The protrusions were more visible near the peripheral region of the biofilm clusters and became increasingly abundant during later stages of biofilm development. The number of thin filaments within individual protrusions varied between one to four filaments (Figures S6A-D). Out of 53 OM protrusions analyzed, 49% had a single thin filament, 28% had two, 19% had three and 4% had four filaments (Figure S6E). While most OM protrusions primarily contained thin filaments, in some cases, we observed that thick filaments extended for short distances before transitioning into the thin filaments that continued over longer spans (Figures 3B and 3D-G). Notably, we observed thin filaments that were directly attached to the flagellar hook and motor, indicating that thin filaments can assemble independently (Figures 3H-J, Movie S5).

### Structural plasticity of flagellar filaments within biofilms

To understand structural differences between thick and thin flagellar filaments, we performed *in situ* subtomogram averaging (STA) on flagella present within the 48 h biofilms (Figure S7). The thick filament was resolved to 8.8 Å, while the application of helical symmetry to the thin filament resulted in a resolution of 7.1 Å (Figures 4A-B, S7 and S8). The thick filament displayed two concentric tubes, the outer tube (sheath), previously attributed to FlaA (TDE1712), surrounding an inner tube (core) composed of FlaB proteins (FlaB1/FlaB2/FlaB3)^28^. The inner FlaB core of the thick filament is structurally equivalent to the thin filament, as the averaged densities of the thin filament and the core of the thick filament are superimposable, and both accommodate the FlaB model (Figures S9). However, individual FlaB isoforms could not be distinguished due to insufficient resolution. The outer sheath largely exhibited density consistent with FlaA organization (Figure S9A), however, one region was poorly resolved and displayed disrupted symmetry, suggesting local heterogeneity in sheath assembly (Figure 4A). This observation is consistent with recent high-resolution studies of purified *T. denticola* flagellar filament, which identified an asymmetric sheath-associated patch composed of four additional proteins^29,30^. Although the resolution of the present reconstruction was insufficient to assign these components, the disrupted asymmetric density observed here may represent the corresponding region.

**Figure 4.**
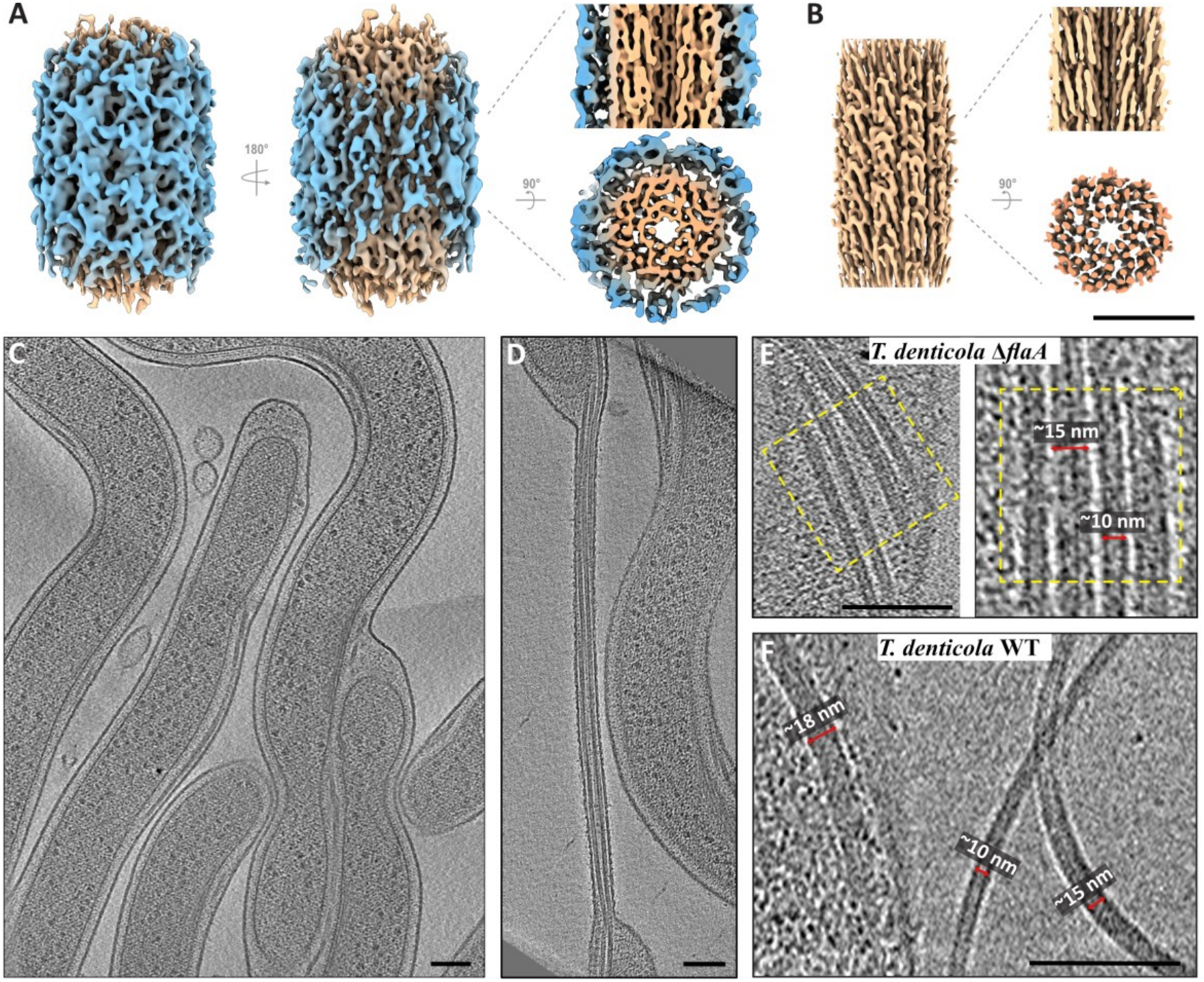
Flagellar filament architecture in wild-type and Δ*flaA T. denticola* biofilm. (A) Sub-tomogram averaging (STA) of thick flagellar filaments. Light blue density represents the outer lattice, and the light orange corresponds to the inner core. (B) STA of thin flagellar filaments after applying helical symmetry. (C) Tomographic slices showing biofilm formation by Δ*flaA* mutants similar to the wild type. (D) OM protrusion encasing flagellar thin filaments enabling intercellular interaction. (E) Two distinct flagellar filaments (∼15 nm and ∼10 nm in diameter) present in *T. denticola* Δ*flaA* mutant, compared to (F) wild-type (WT) *T. denticola* biofilms, in which flagellar filaments of three different diameters (∼18 nm, ∼15 nm, and ∼10 nm) were observed. Scale bar (A-B): 10 nm; (C-F): 100 nm.

To investigate the role of the major outer sheath protein FlaA in flagellar biogenesis, we imaged *T. denticola* ATCC 35405 Δ*flaA* biofilm using cryo-ET (Figures 4C-E, S10). Interestingly, flagellar filaments were still visible in the Δ*flaA* mutant, but filament thickness varied between 10 −15 nm (Figures 4D-E), and the 18 nm thick filaments characteristic of the parent strain were absent (Figure 4F). The presence of the intermediate 15 nm filaments suggests incorporation of additional outer sheath associated flagellar proteins onto the FlaB core. Notably, the Δ*flaA* mutant was still able to form biofilms and produced OM protrusions encasing thin filaments (Figures 4D). These observations indicate that some sheath-associated components and OM protrusions around thin filaments can form independently of FlaA, pointing to a more modular flagellar sheath organization that can be explored further in future.

## Discussion

Spirochetes in nature are known for their motility using periplasmic flagella. While they can form biofilms at various disease sites, the mechanisms governing their transition from a motile to a biofilm state remain poorly understood. Here, we used CLSM-FISH to visualize the intact 3D architecture of biofilms formed by the oral pathogen *T. denticola* throughout their development and maturity, while cryo-ET, cryo-FIB and STA revealed the ultrastructural organization of biofilm associated cellular assemblies at molecular resolution. We demonstrated that the transition from planktonic to biofilm state is characterized by dramatic changes in cellular morphologies, possible lateral fusion of multiple cells, unique 3D organizations and a pronounced reorganization of flagellar architecture, marked by transitions between distinct thick and thin filament states.

### Emergence of complex interactions underlying unique 3D biofilm architecture

Cryo-ET analysis of *T. denticola* biofilms revealed that cells are elongated and intertwined within the biofilm matrix, with interstitial spaces filled with OMVs of varying sizes and additional unidentified components. These components are likely part of the extracellular matrix, which are crucial for biofilm stability and bacterial adhesion. OMVs have been shown to play key roles in bacterial adhesion, particularly during the early stages of biofilm formation^31^, and possibly contain periplasmic enzymes and toxins that can degrade antimicrobials, enhancing biofilm resistance^32^.

At the core of the biofilm, individual *T. denticola* cells were observed to encapsulate multiple protoplasts within a single, continuous OM, resulting in unusually thick, fused cellular structures. These unique 3D assemblies ultimately gave rise to complex structures like round bodies and braid-like organizations, which were often accompanied by the bundling of periplasmic flagella, that wrapped tightly around the internalized protoplasts, potentially contributing to structural stability. It is possible that in *T. denticola* biofilms, under stress conditions, cells remodel their OM to facilitate intercellular connections, allowing them to share internal resources and maintain homeostasis in unfavorable environments. Such structures are rare in bacteria but may provide a survival advantage in nutrient-limited or stressed biofilm microenvironments.

Cryo-ET analyses of biofilms revealed that *T. denticola* cells reorganized into several distinct 3D structures: (i) round bodies, (ii) multiple parallel or end-to-end protoplast chains and (iii) unique braids in which multiple cells interlace to create a complex, rope-like architecture (Figures 1F, H-I). These braids exhibited flared ends and appeared to link separate cell clusters, potentially facilitating long-range interactions within the biofilm.

### Structural remodeling of flagellar filament in biofilms

Within biofilms, *T. denticola* produced numerous OM protrusions that appeared to mediate cell-cell interactions. Cryo-ET revealed that these structures encapsulated multiple thin flagellar filaments that lacked the outer FlaA sheath. To our knowledge, this is the first report to describe OM encased flagellar filaments contributing to intercellular connectivity within biofilms. Compared to motile cells, we observed a marked increase in the number of thin flagellar filaments within biofilms. Interestingly, we captured multiple instances of transition from thick to thin within the same flagellar filament. These findings suggest a functional adaptation of periplasmic flagella in the non-motile biofilm state, potentially reflecting a shift from a primarily motile role toward a unique and uncharted structural or sensory function within the sessile biofilm environment. This transition, to some extent, is analogous to the doublet-to-singlet microtubule remodeling observed in eukaryotic cilia, where cytoskeletal reorganization underpins changes in structure and function^33^.

### Two-step transition from motility to biofilm

STA analysis identified the thin filament as the FlaB-based core of the thick, sheathed flagellum. On this basis, we propose that *T. denticola* transitions from the motile to biofilm state through a two-step process (Figure 5)*. Step 1 – Flagellar remodeling:* At the onset of biofilm formation, adherent cells may remodel their thick, sheathed periplasmic flagella through loss or reorganization of the FlaA containing sheath, leaving thinner FlaB-core filaments. Alternatively, thin FlaB-containing filaments may be newly assembled during biofilm-associated OM remodeling. Dissociation or degradation of the FlaA sheath during protoplast formation could also contribute to the emergence of these thin filaments, although the mechanism underlying this transition remains unresolved. *Step 2 – Morphological adaptation in the mature biofilm:* Our cryo-ET data of established biofilms show that the reduction in thick flagella and a predominance of thin filaments correlates with substantial changes in cellular morphology and ultrastructure, including intertwined cell arrangements, OM encased thin filament protrusions and frequent OM fusion events (Figure 5). It is unlikely that these events would occur until motility ceases. Therefore, these structural changes are likely facilitated by the altered flagellar composition, enabling biofilm characteristics such as cell-cell adhesion, maintenance of cellular homeostasis and enhanced protection from the harsh oral environment to be achieved. The interconnected flagellar filaments may therefore provide one mechanism for intercellular tethering during *T. denticola* biofilm growth. Unlike many bacteria with external flagella that are reduced or lost during biofilm formation, spirochetes retain periplasmic flagella within the cell envelope, potentially allowing these structures to be repurposed in the sessile state. Together, these observations support a model in which remodeling of periplasmic flagella accompanies the morphological adaptations associated with *T. denticola* biofilm formation.

**Figure 5.**
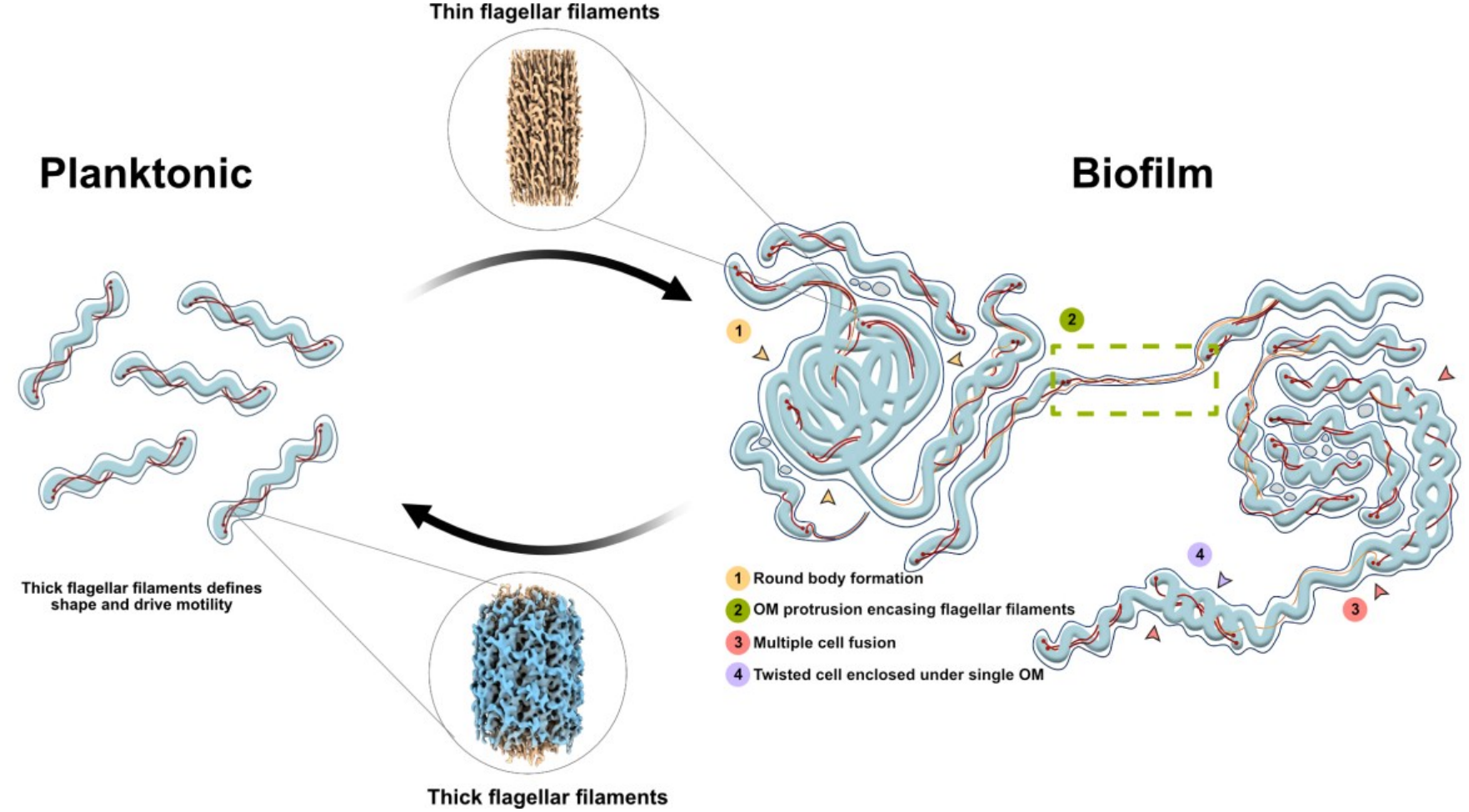
Schematic representative of *T. denticola* transition between planktonic and biofilm states. Several structural and morphological changes underpin the transition of *T. denticola* from motile to biofilm state, including round body and braid-like assembly formation, OM protrusions, OM sharing between fused cells and structural remodeling of flagellar filaments.

## Acknowledgements

This project was supported by an NHMRC grant (APP1196924) and Cumming Global Centre for Pandemic Therapeutics, Peter Doherty Institute for Infection and Immunity grant (CGCPT00060) awarded to DG, NHMRC grant APP1193647 to ECR, Australian Dental Research Foundation grant (0276-2022) awarded to BP, DG, PDV and ECR and US Public Health Service grant DE025225 to JCF. BP is supported by the Melbourne Research Scholarship. We thank Doulin C. Shepherd for their help with the EM pipeline. We also acknowledge the Ian Holmes Imaging Centre and the Biological Optical Microscopy Platform at the University of Melbourne for access to microscopy facilities.

## Authors contributions

Conceptualization, D.G., P.D.V.; study design, D.G., B.P., A.P.,L.T., P.D.V., E.C.R.; methodology, B.P., A.P., M.D.J., J.C.F., M.P.G-M., P.D.V., D.G.; formal analysis, B.P., A.P., J.C.F., M.P.G-M., E.C.R., P.D.V., D.G.; investigation, B.P., L.T., A.P., J.C.F., M.P.G-M., E.C.R., P.D.V., D.G.; data curation, B.P., L.T., A.P., J.C.F.; writing – original draft, B.P., L.T., and D.G.; writing – review & editing, all authors; funding acquisition, D.G., E.C.R., J.C.F., P.D.V.

## Data availability

Subtomogram averages of thick and thin flagellar filaments are available under accession codes EMDB-71716 and EMDB-71717, respectively.

## Materials and Methods

### Bacterial strains and growth

In this study *Treponema denticola* ATCC 35405 was used. *T. denticola* was grown in 100% oral bacteria growth medium (OBGM) as described previously^34^ at 37 °C in a MACS MG500 anaerobic workstation (Don Whitley Scientific, U.K.). For biofilm, bacteria were grown to an optical cell density of 0.2 at 650 nm wavelength (OD650). Then 500 μL of culture aliquoted into cryovials and snap-frozen in liquid nitrogen to store at −80 °C for future biofilm experiments.

### Construction of *T. denticola* Δ*flaA* mutant

TDE1712 DNA is flanked by TDE1711 (annotated as encoding a tetratricopeptide repeat protein) and TDE1713 (encoding a hypothetical protein with a GerMN domain found in a *Bacillus* sporulation protein). DNA fragments including portions of the open reading frames flanking *T. denticola flaA1* (TDE1712) and the P-*ermB-aphA2* cassette encoding kanamycin resistance (KmR)^35^ were amplified by PCR using Phusion polymerase (New England Biolabs) from *T. denticola* ATCC 35405 genomic DNA and pCF738 respectively, using oligonucleotide primers listed in Table S1. These primers include restriction sites engineered for sequential cloning into pUC18. Plasmid constructs were introduced into *E. coli* JM109 by standard CaCl2/heat shock transformation, finally yielding pCF1181 (Figure S10A). The plasmid construct was verified by PCR screening (Table S1) and by whole plasmid DNA sequencing (Eurofins) showing that the KmR cassette had replaced nucleotide residues 1–860 of the 1,050 bp *flaA* gene (TDE1712). In addition to the 3’ end of TDE1712, the flanking regions contain all but the first 121 bp of TDE1713 (encoding a hypothetical protein) and all but the last 474 bp of TDE1711(encoding a tetratricpeptide repeat protein).

For introduction into *T. denticola*, pCF1181 was propagated in *E. coli* JM110 (*dam*, *dcm*), after which the nonmethylated plasmid was digested in PstI+SacI+ScaI. The 2.4 kb PstI-SacI pCF1181 fragment containing *flaA1* flanking DNA and the KmR cassette was gel-purified and approximately 1 µg was used to transform *T. denticola* CF637 (ATCC 35405 ΔTdeIII). We used this host strain because the transforming DNA fragment contained four TdeIII recognition sites (GGNCC) for *T. denticola* Type II restriction enzyme TdeIII^36^, which would likely interfere with successful recovery of transformants. Electrotransformation of *T. denticola* was done as described previously^37^ with minor modifications^35^. KmR colonies were isolated in TYGVS semisolid medium containing 0.8% Noble agar supplemented with Km (25 µg/mL). KmR colonies were screened by PCR using primer pairs (Table S1) directed to the full *flaA1* coding region and promoter (CX717-CX718) and to primers directed to the *flaA1* promoter and the middle of aphA2 (CX718-CX1556). Transformants were passaged twice in TYGVS-Km broth medium containing 0.95% methylcellulose, then grown in standard TYGVS-Km broth medium. Purity of *T. denticola* parent and mutant strains was verified by darkfield microscopy. Parent and mutant strains were further screened by western immunoblotting using antibodies specific for FlaA1 (TDE1712), Msp^38^, FhbB^39^ and PrtP^40^(Figure S10B).

### Biofilm culture

Biofilms were grown in a custom-designed flow cell consisting of a hollow chamber made from a clear acrylic block, with a coverslip attached to one side and a lid on the opposite side. The internal channel used for biofilm growth measured 35 × 10 × 10 mm. Inlet and outlet ports were located at opposite ends of the channel and positioned 7 mm and 3 mm above the base, respectively (Figure S1A). The removable lid provided access to the biofilm formed on the coverslip at the base of the channel.

For sterilization, sodium hypochlorite (0.5% v/v) was pumped through the flow cell system for 4 h at a flow rate of 10 ml/h, followed by a sterile water wash for equal duration. The flow cell was then incubated overnight with pre-reduced 20% OBGM at 37 °C inside the MACS MG500 anaerobic chamber to condition the coverslip surface for biofilm growth. The following day, the system was inoculated with snap-frozen stocks and incubated for 1 h before initialing a constant flow of 20% OBGM at 3 ml/h for biofilm growth.

### Fluorescent *in situ* hybridization of biofilm

For fluorescent labelling, *T. denticola* ATCC 35405-specific oligonucleotide DNA probe (5’-GCTCCTTTCCTCATTTACCTTTAT-3’)^41^, labeled at the 5’ end with Alexa Fluor 555 (Thermo Fisher Scientific, Socresby, Australia) was used. Following biofilm growth, intact biofilms were fixed within the flow cells using 2% paraformaldehyde (PFA) for 4 h, with the inlet and outlet clamped. Pre-and post-fixation washes with PBS were performed for 1 h at a flow rate of 3 ml/h. Fluorescence *in situ* hybridization (FISH) was performed by adapting standard protocols^42,43^. Briefly, hybridization buffer (0.9 M NaCl, 20 mM Tris-HCl pH 7.5, 0.02% SDS, 30% Hi-Di formamide; Thermo Fisher Scientific, Socresby, Australia) containing 3 pmol/μl of the probe was added and allowed to hybridize for approximately 6 h. Flow cells were subsequently washed thrice with wash buffer (400 mM NaCl, 20 mM Tris-HCl pH 7.5, 5 mM EDTA), incubated for 25 min at 48°C, and rinsed with ice-cold water. Flow cells were then air-dried, mounted with a 60% glycerol solution before sealing with coverslips.

FISH-stained biofilms were examined using a Zeiss 980 laser scanning confocal microscope equipped with 20×, 40×, and 63× Plan-Apochromat objectives with numerical apertures of 0.8, 1.3, and 1.4, respectively. Images were acquired at a resolution of 7-15 pixels/µm with four frame averaging. Image processing and pseudo-coloring were performed in Fiji^44^.

Biofilm surface coverage was quantified from ten 100 × 100 µm fields of view (FOVs) at each time point. Each FOV was analyzed independently in Fiji. A threshold was manually adjusted to encompass the fluorescent area occupied by the FISH-labelled biofilm. Under Analyze > Set Measurements, Area Fraction was selected and the “Limit to threshold” option was enabled. The area fraction was then measured and expressed as the percentage of the total 100 × 100 µm FOV occupied by fluorescent biofilm signal (% area).

FISH of clinical plaque samples followed the same fixation, hybridization and washing procedure used for the flow-cell biofilms, with the exception that freshly collected subgingival plaque was transported to the laboratory in 20% OBGM and processed within 30 min of collection. Multiplex FISH was performed using oligonucleotide probes targeting multiple periodontal bacterial taxa, including the *T. denticola*-specific probe described above.

### Cryo-electron tomography sample freezing

For cryo-ET, biofilms were gently scraped from the coverslip surface of the flow cell using a blunt tip, while keeping the biofilm structure largely intact. For biofilm thinner than ∼5 µm, samples were mixed with BSA coated 10 nm colloidal gold beads (Sigma-Aldrich, Australia) prior to grid preparation. Samples were then applied to glow-discharged copper R2/2 Quantifoil holey carbon grids (Quantifoil Micro Tools GmbH, Jena, Germany). Vitrification was performed using a Vitrobot IV (FEI Thermo Fisher Scientific) operated at 100% chamber humidity. Grids were blotted for 4 s using a blot force of 8 and subsequently plunge-frozen in liquid ethane.

For biofilms thicker than ∼5 µm, high pressure freezing (HPF) was used for vitrification. Type B planchettes (PELCO® Freezer Hats, Brass, Specimen Holders, 0.0/0.3mm) were sequentially sanded with 1,200-, 7,000-, and 15,000-grit sandpaper and then polished with metal polish to remove concentric rings from manufacturing, following the “waffle method” protocol^45^.

Planchettes were coated with 1-hexadecene for ∼30 min prior to freezing. In parallel, R2/2 Quantifoil holey carbon finder grids (Quantifoil Micro Tools GmbH, Jena, Germany) were prepared by applying an additional 20 nm carbon coating on the carbon side using a Compact Coating Unit (CCU-010 HV, High Vacuum) to increase grid rigidity. Prior to freezing, the grids were glow-discharged for 1 min on the grid bar side. For waffle assembly, a planchette was placed with the flat side facing up and the grid was positioned on top with the grid bar side facing up. 4 μL of sample was applied to the grid, followed by placement of a second planchette with the flat side facing down. The assembled sandwich was then loaded into a high-pressure freezing instrument (HPF Compact 03) for vitrification.

### Cryo-focused ion beam (FIB) milling

Plunge-frozen samples were milled using a conventional cryo-FIB approach, whereas HPF-frozen samples were milled using the waffle method on Aquilos 2 (Thermo Fisher Scientific). Prior to milling, grids were sputter-coated with platinum for 15 s (30.0 mA, 10 Pa) to minimize electron beam-induced charging, followed by deposition of organometallic platinum for 2 min to protect the sample surface during milling. For waffle milling, initial trenches were milled orthogonally to improve access for lamella preparation. The milling angle ranged from 16° to 20°. Pre-cleaning was performed at 45° (7 nA), 30° (7 nA), and at the final milling angle (3 nA) to remove excess material beneath the prospective lamellae. Stress-relief cuts (notches) were then introduced at the milling angle. For both conventional and waffle preparations, stepwise milling was performed with a gradual reduction in ion beam current at each stage, following the waffle method protocol. Finally, lamellae were polished at low current to achieve a final thickness of 200–300 nm.

### Cryo-electron tomography data collection

Data were collected on a Titan Krios G4 cryo-electron microscope operated at an accelerating voltage of 300 kV and equipped with a K3 direct electron detector and a Gatan BioQuantum energy filter (20 eV slit). Tilt-series were recorded using a dose-symmetric acquisition scheme in Tomography 5 software (v5.14; Thermo Fisher Scientific), spanning a tilt range of ±51° with 3° angular increments. For lamellae, prior to data collection, the stage was tilted to match the milling angle, and this orientation was defined as 0° tilt for subsequent tilt-series acquisition. Imaging was performed at a defocus of −8 μm and a pixel size of 3.39 Å/pixel, with a total fluence of 120 e^-^/Å^2^. For subtomogram averaging (STA) of flagellar filaments a separate tilt-series dataset was collected at pixel size of 1.603 Å/pixel with a tilt range of ±60° and 3° increments. This dataset was acquired in movie mode with a defocus of −4 μm and total fluence of 120 e^-^/Å^2^.

### Cryo-electron tomography data processing

Tilt-series alignment and tomogram reconstruction were performed following previously described^46–48^. Briefly, using the IMOD software package^49^, integrated within Scipion^50^. Initially, x4 binned tilt-series (13.56 Å/pixel) were aligned using IMOD. For lamella datasets, movie frames were first motion-corrected using MotionCorr3, and the resulting tilt series were aligned using AreTomo2^51^. The aligned tilt-series were then used for tomogram reconstruction using either Tomo3d or IMOD^52^. To improve interpretability, tomograms were deconvolved using IsoNet version 0.2^53^ where necessary, based on noise levels or feature clarity.

STA datasets were pre-processed using software packages integrated within Scipion^50^. Images were motion corrected using MotionCorr3^54^. CTF (contrast transfer function) estimation was done using Gctf^55^. Tilt series at x8 binning (12.82 Å/pixel) were manually aligned using IMOD^49^ and deconvolved using Warp^56^ prior to tomogram reconstruction using IMOD.

### Subtomogram averaging

For STA, two initial particle sets of thick and thin filaments were manually picked from approximately 6 to 7 slices of bin x8 tomograms (12.82 Å/pixel) using crYOLO (v1.9.9)^57^ in filament mode. These picked slices were used for training a convolutional neural network (CNN)-based model. The generated models were then employed to pick particles across all tomograms. After crYOLO^57^ based Picking, the picked filaments were manually inspected and curated using EMAN2^58^. Using RELION-4^59^, 4,848 pseudo-subtomograms from 65 tomograms (thick flagellar filaments) and 2,988 pseudo-subtomograms from 49 tomograms (thin flagellar filaments) were extracted with box size 72 voxels and 52 voxels, respectively, at binning level x4 (6.41 Å/pixel). These pseudo-subtomograms were then aligned and averaged to generate an initial average, the refined coordinates from the initial alignment were subsequently used to re-extract particles from each tilt at x2 binning (3.21 Å/pixel). At this binning level, several rounds of refinement and classification were conducted to improve the map quality. For thin flagellar filament, helical parameters were determined using the refined map, and helical symmetry (twist: −33.32° and rise: 23.84 Å) was imposed in further refinements. Final refinements were carried out on unbinned data (1.603 Å/pixel) extracted with box size 220 voxels for thick filaments and 192 voxels for thin filaments. The final maps were generated using 3,486 particles for the thick filament and 2,892 particles for the thin filament. Final resolutions of the volume maps were estimated using half maps in RELION-4^59^ based on Fourier shell correlation (FSC) at a cutoff of 0.143.

### Tomogram segmentation

3D segmentation of tomographic volumes was carried out in Dragonfly software (version 2022.2)^60^. Following data import, tomograms were processed with built-in filtering tools to improve contrast and reduce noise. 15 to 20 slices per tomogram were manually segmented to generate training data. The segmented slices were used to train a U-Net based neural network employing a 2.5D input configuration comprising 5 consecutive slices^61^. After iterative training, trained model was applied to segment entire tomograms, and the outputs were manually curated when necessary. The color-coding scheme used for individual classes as follows: OM (blue: #00557f), IM (cyan: #339b9b), Thick flagellar filaments (red: #690000), Thin filaments (cream: #ffbd9b), Flagellar motor (violet: #aaaaff), Unknown structure (grey: #949191). 2D images and 3D movies were produced using Dragonfly’s built in tools.

