## Supplementary Information for "Molecular basis of biofilm formation by the human oral pathogen *Treponema denticola*"

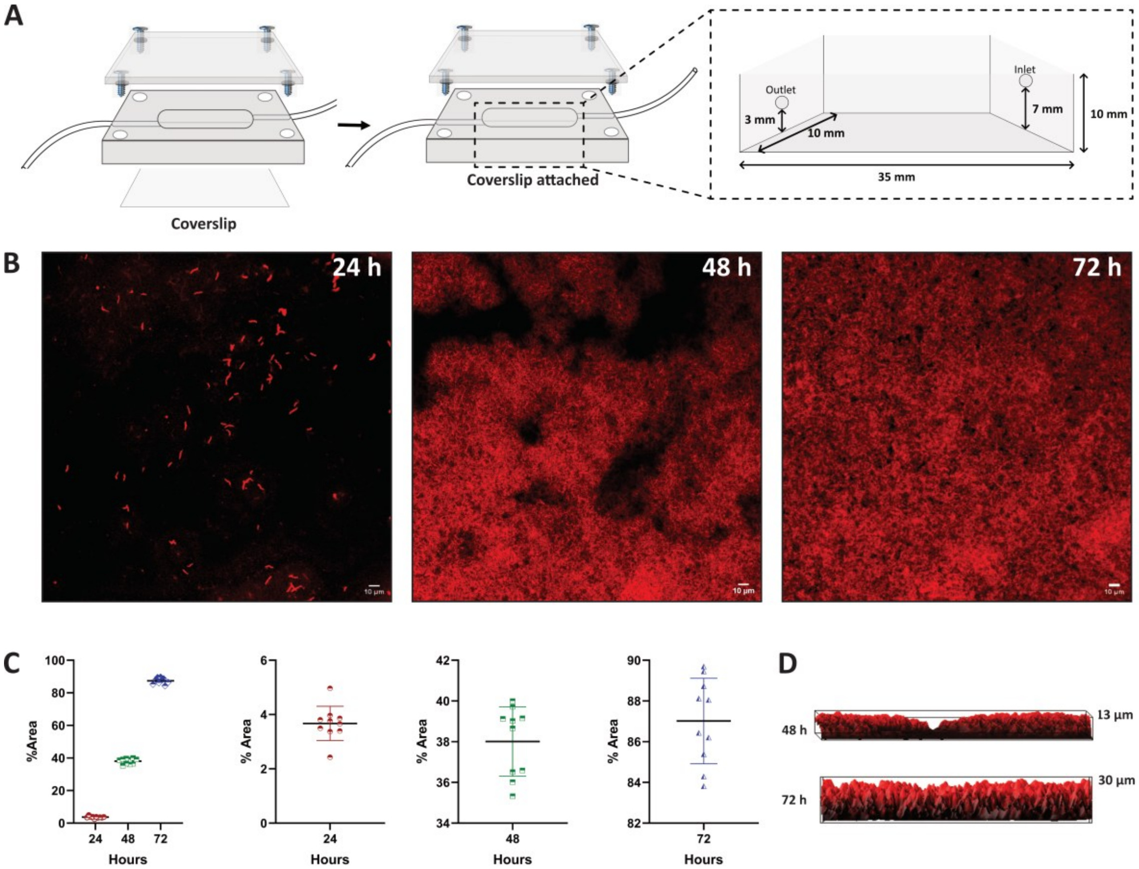


**Supplementary figure 1. CLSM-FISH analysis of *T. denticola* biofilm.** (A) Customized flow cell design. (B) An overview of *T. denticola* biofilm formation on the surface of customized flow-cell at time points 24 h, 48 h and 72 h. (C) Graph showing percentage area coverage by *T. denticola* at different time points of biofilm growth. Each point represents an individual 100 × 100 µm field of view (n = 10 FOVs per time point). Horizontal lines indicate mean ± standard deviation. (D) Representative Z- plane views from CLSM images of *T. denticola* biofilm at 48h and 72h.

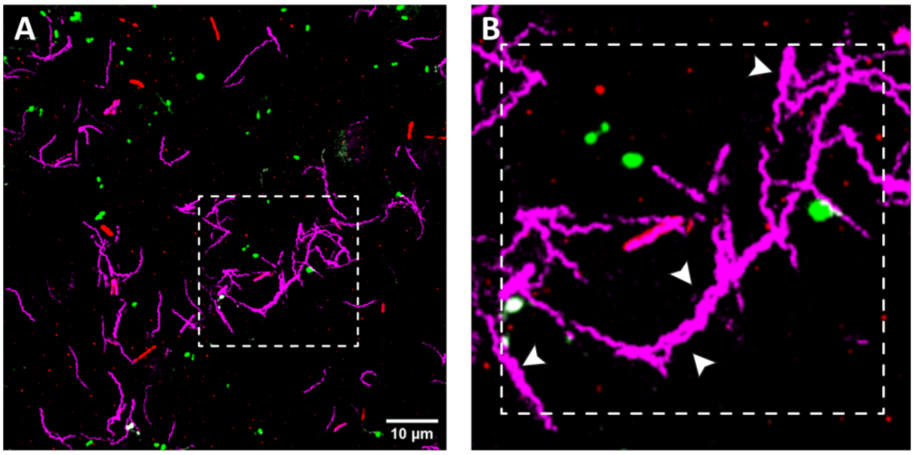


**Supplementary figure 2. Patient-derived periodontal biofilm analysis.** (A) CLSM-FISH analysis of patient-derived plaque samples, showing presence of *T. denticola* cells (pink) among other different bacteria. (B) Enlarged view of the white dotted area in (A) showing *T. denticola* cells forming braid-like assemblies (white arrowheads).

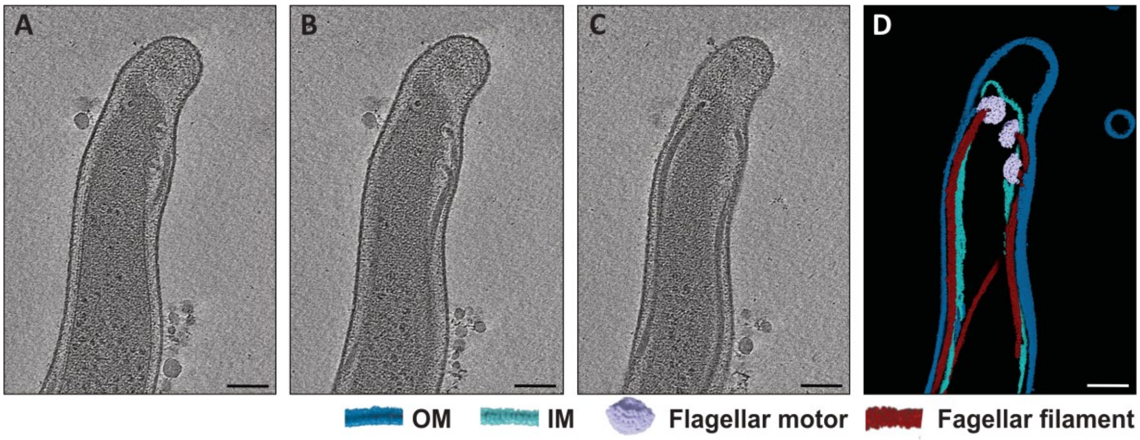


**Supplementary figure 3. Cryo-ET of *T. denticola* planktonic cell.** (A-C) Tomographic slices at different z-planes showing cellular features of a planktonic *T. denticola* cell. (D) Segmentation of the same cell highlighting the periplasmic flagellar filaments enclosed by the outer membrane (OM) and their attachment to flagellar motors embedded in the inner membrane (IM). Scale bar 100 nm.

.

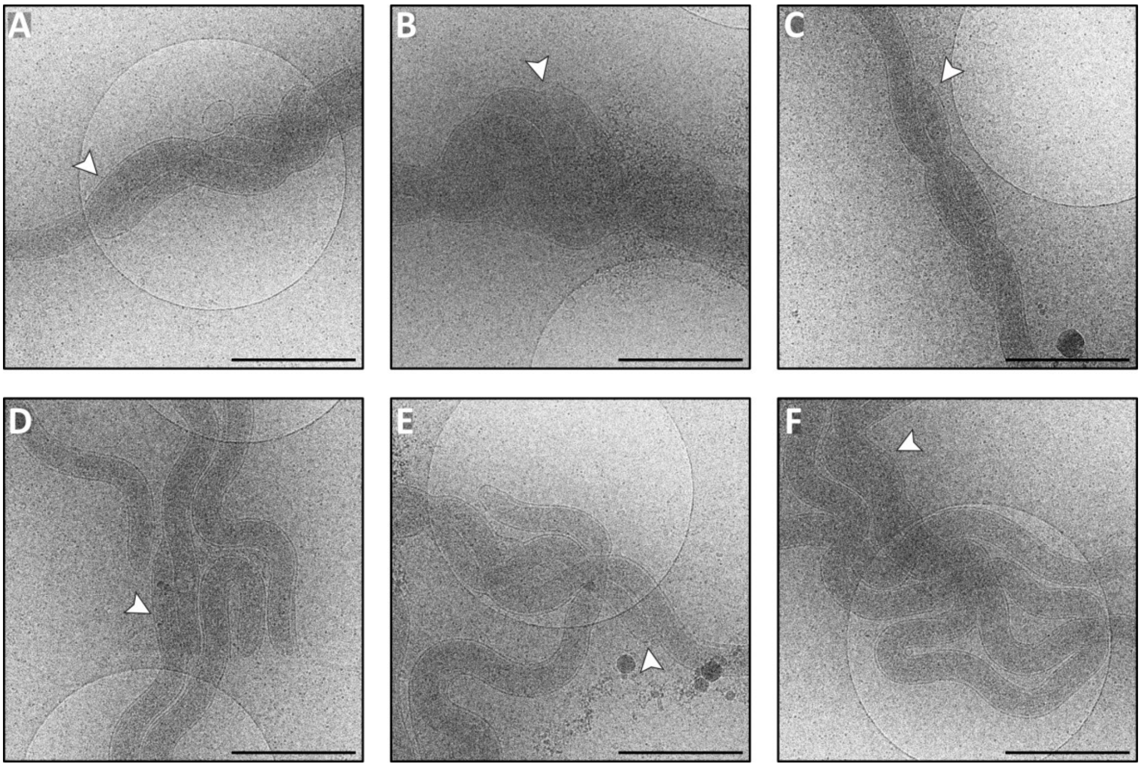


**Supplementary figure 4. Multiple protoplasts encased within single OM observed in partially disrupted *T. denticola* biofilm.** (A-F) 2D projection image of a gently detached biofilm showing multiple overlapped protoplasts encased within the same OM forming end-to-end chain. White arrowheads indicating overlapped regions. Scale bar 1 µm.

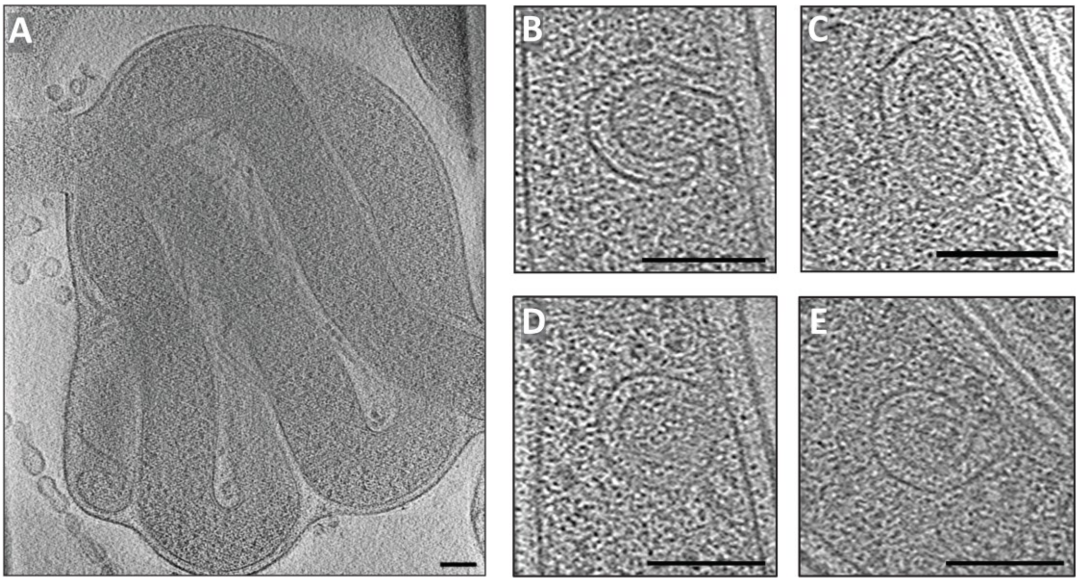


**Supplementary figure 5**. **Features observed in *T. denticola* biofilm**. Tomographic slices showing (A) Round body encased within a single OM; protoplast is folded resembling a ball of yarn. (B)-(E) Mesosome-like unknown structure within the cytoplasm originating from the IM. Scale bar 100 nm.

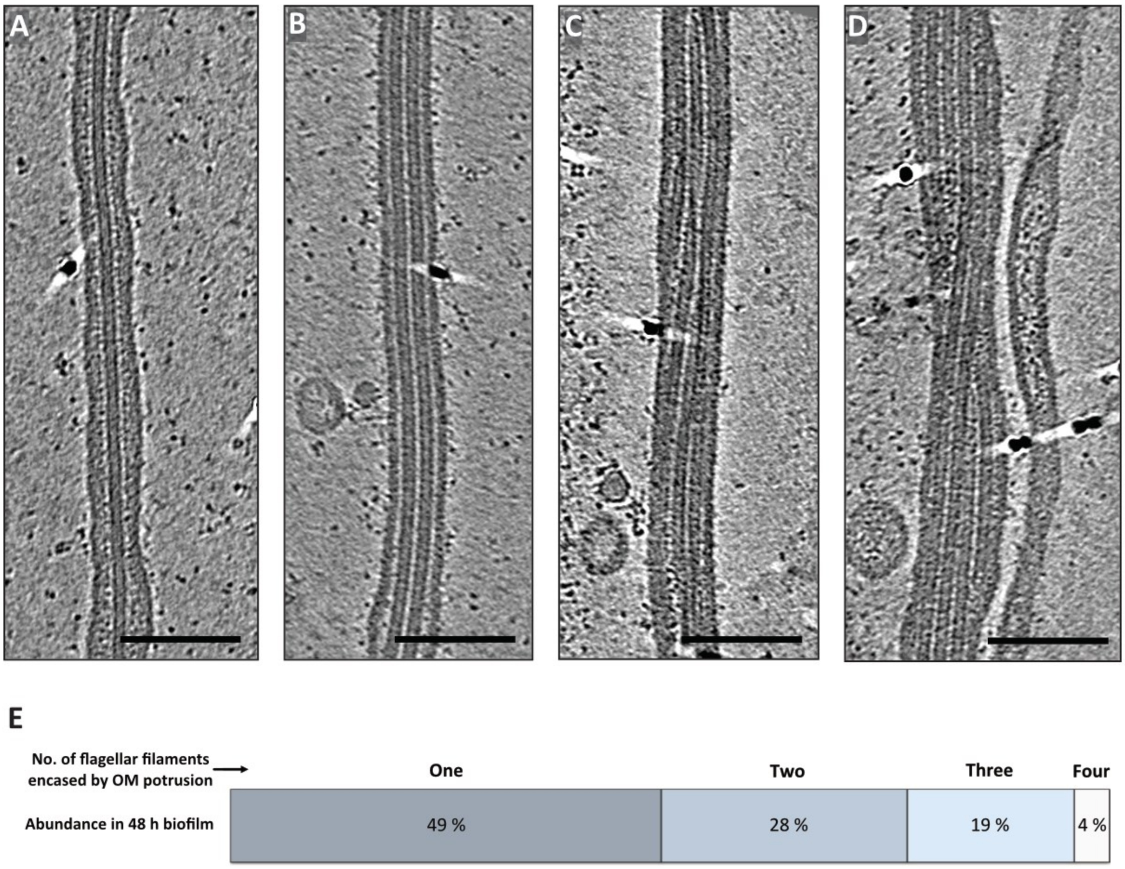


**Supplementary figure 6. Variable numbers of thin filaments traversing the OM protrusion.** Tomographic slices showing within the biofilm (A) one, (B) two, (C) three, and (D) four thin filaments traversing through the OM protrusions. Scale bar 100 nm. (E) Stacked bar graph represents abundance of the variation in the number of flagellar thin filaments present in OM protrusion across biofilm.

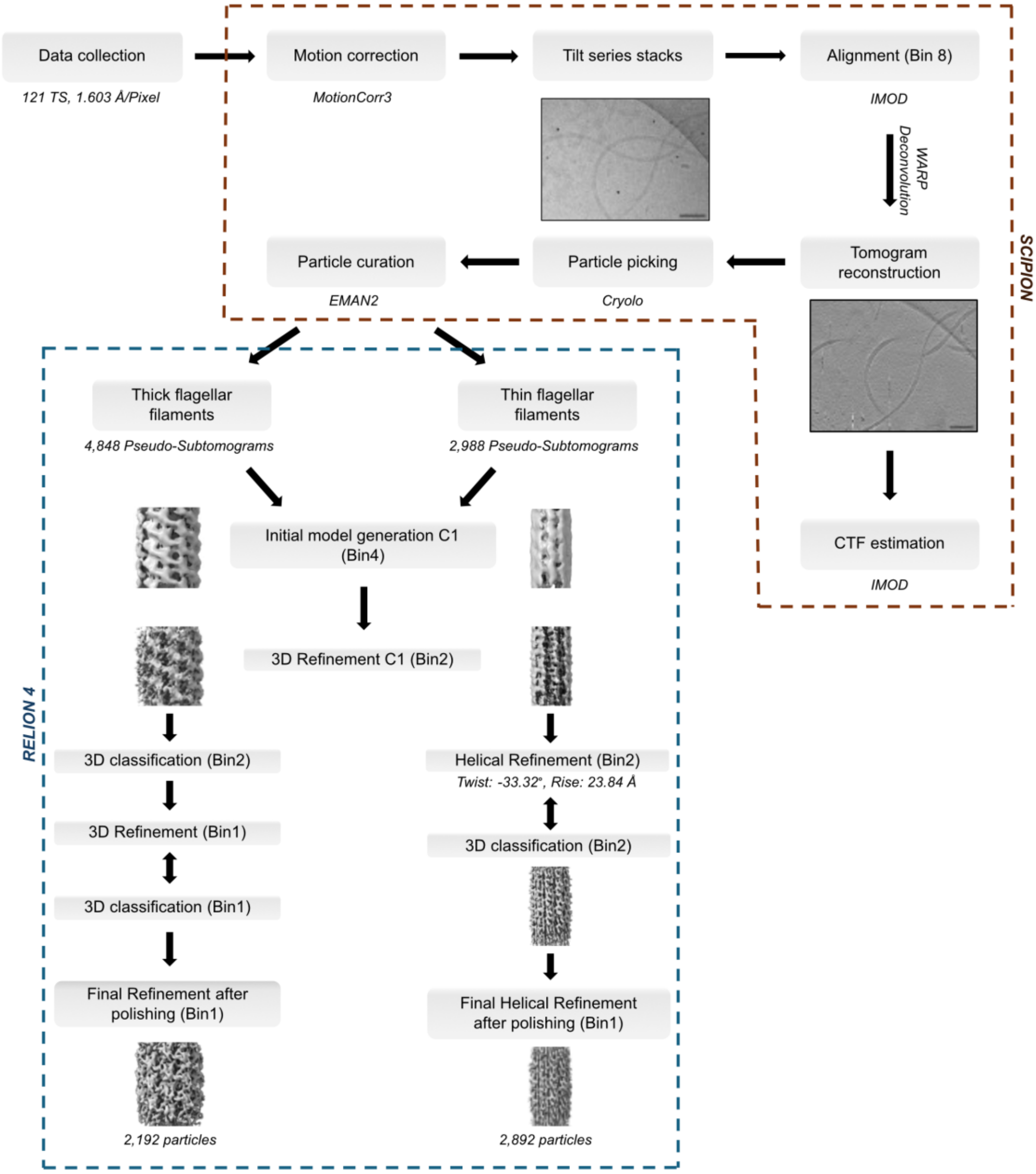


**Supplementary figure 7. Cryo-ET and STA Workflow for flagellar filaments.** Workflow shows different steps during tomogram generation and STA.

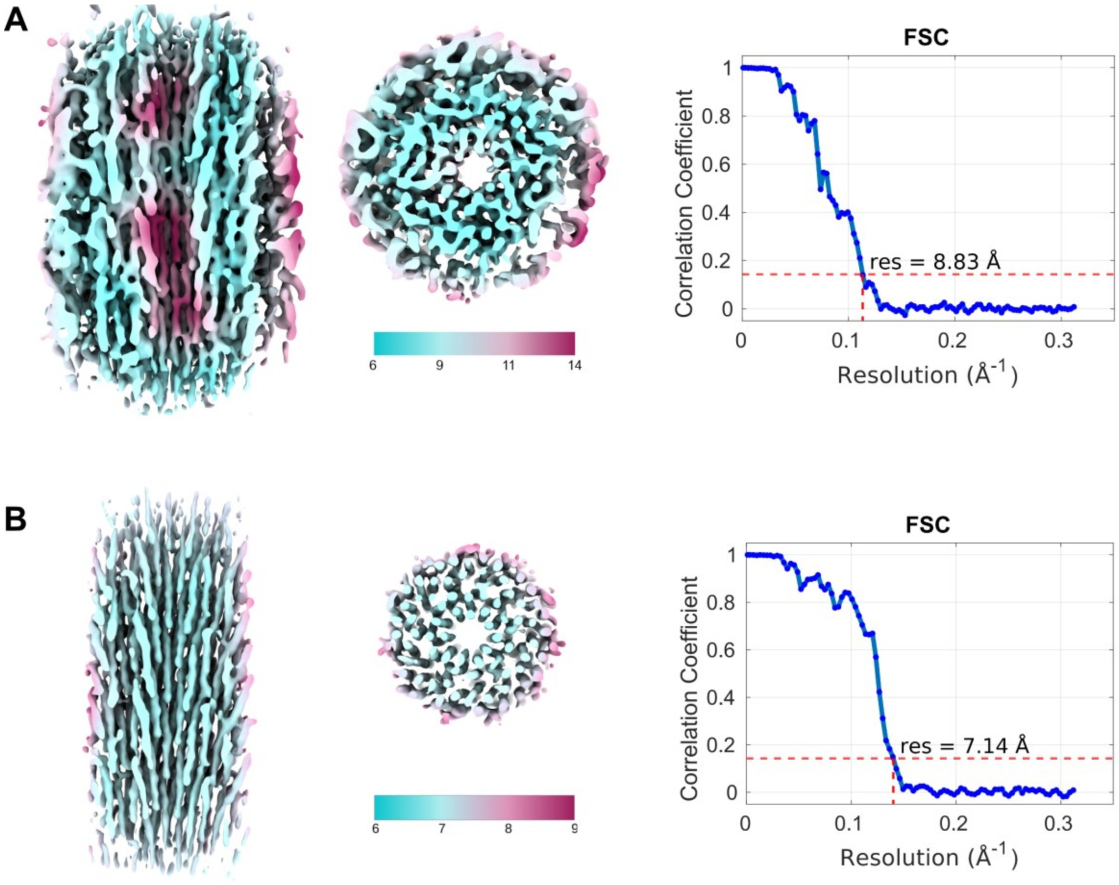


**Supplementary figure 8. Local resolution map and B-factor variation.** Local resolution map of (A) thick flagellar filament and (B) thin flagellar filament and their respective Fourier Shell Correlation (FSC) plots (right). The dotted line indicates the 0.143 threshold.

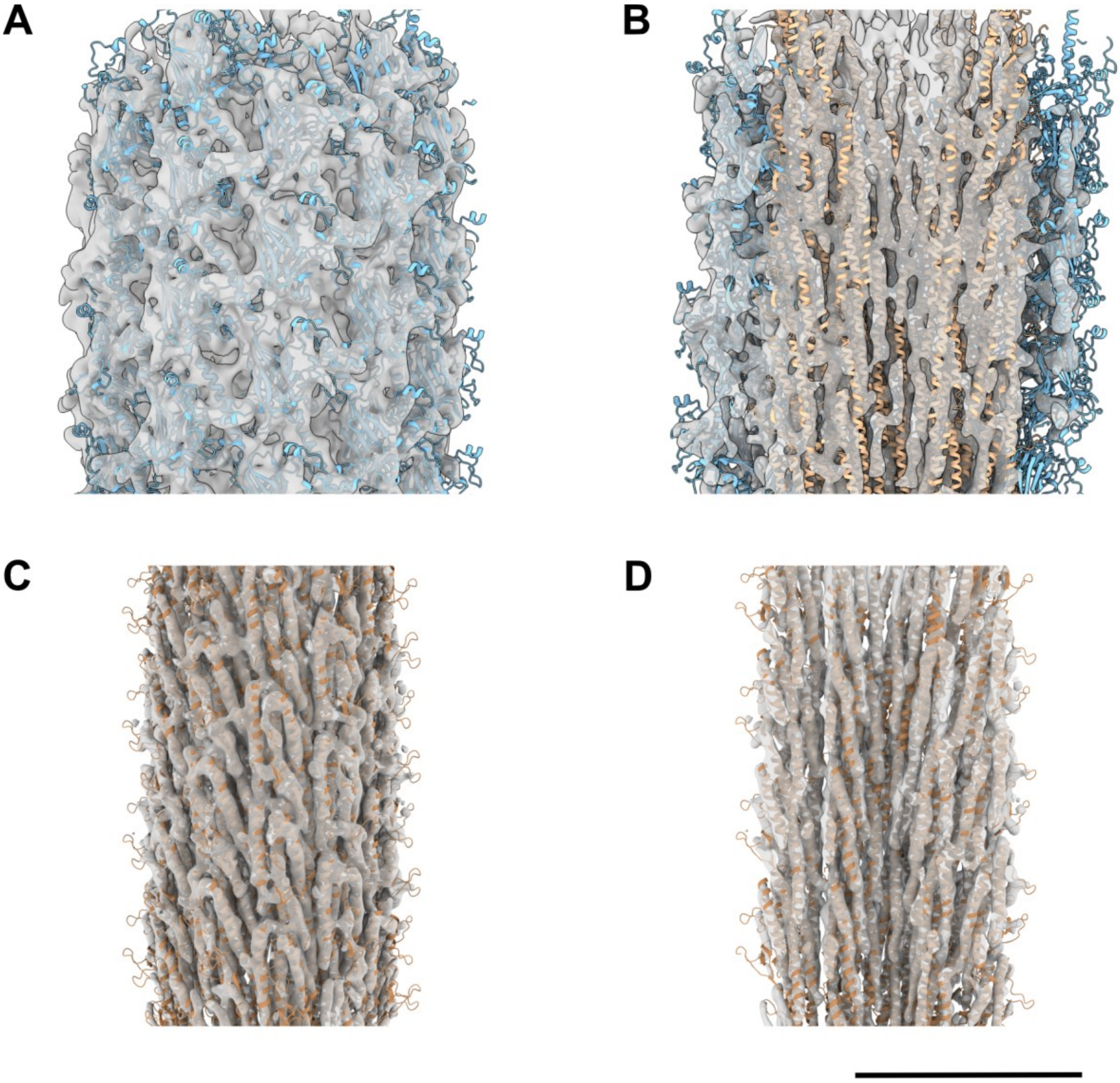


**Supplementary figure 9. Rigid-body fitting of AlphaFold-predicted structure into the subtomogram-averaged density.** (A) Fitting of the AlphaFold-predicted FlaA models into the outer density of the thick flagellar filament (B) Cross-sectional view of the thick flagellar filament showing fitting of FlaA on the outer and FlaB1 models in the inner core densities. (C) Fitting of FlaB1 models into the thin flagellar filament densities. (D) Cross-sectional view of the thin flagellar filament shown in (C). Scale bar: 10 nm.

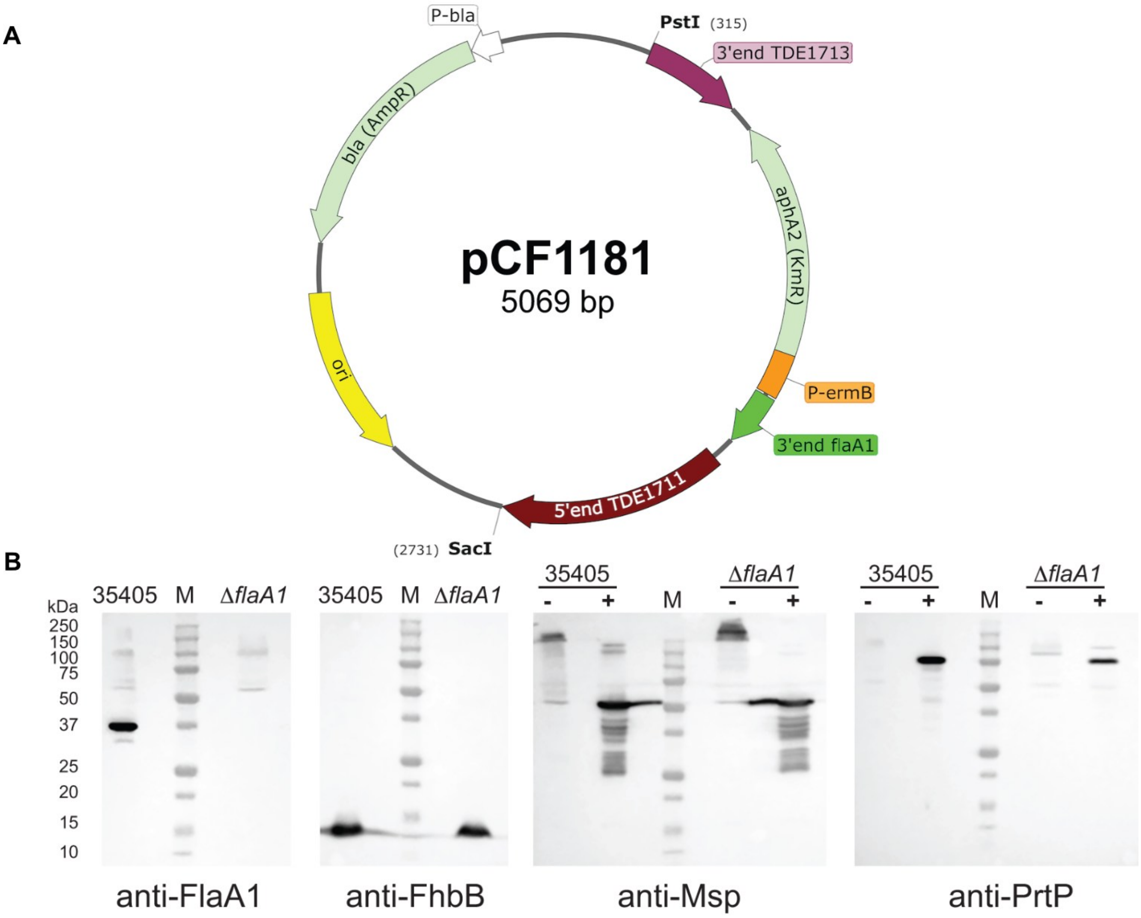


**Supplementary figure 10.** (A) pCF1181 plasmid construct. (B) Western blots of *T. denticola* 35405 and Δ*flaA* mutant in the indicated antibodies. Note that samples for the anti-Msp blot were boiled (+) or not boiled (-) before electrophoresis.

### Supplementary tables:

**Supplementary Table 1 - Oligonucleotide primers used in this study.**

| Name | Target | Sequence* |
| --- | --- | --- |
| CX1824 | mid-TDE1713+PstI-F | AAACTGCAGCCATAACGGGAAAGATTGATACC |
| CX1823 | 5'end *flaA*+BamHI-R | GTTCGGATCCGTCAATAATAATCGCTTCCTCAGC |
| CX1808 | 3'end *aphA2*+BamHI-R | AGCAGGATCCATTTCTAGATGCTCGAGTCA |
| CX1809 | 5'end P*ermB*+KpnI-F | AAAGGTACCGATGGAGCGGAAACGTAAAA |
| CX1810 | 3'end *flaA*+KpnI-F | CGCGGTACCTATTGACAACAGTACGAGACTTTG |
| CX1811 | 3'end TDE1711+SacI-R | TATAGAGCTCTTCGGCAAGCTTCAACTCCT |
| CX998 | M13F primer | TGTAAAACGACGGCCAGT |
| CX1399 | *aphA2* 506-525 | AACTGTTCGCCAGGCTCAA |
| CX717 | *flaA* promoter-F | AGGACTTAAAAGCGGCTC |
| CX718 | *flaA* promoter-R | AAACTCCTCTATGCGCAC |
| CX1556 | *aphA2* 5' end-R | GCAGGAGCAAGGTGAGAT |

* Engineered restriction sites underlined.

### Supplementary Information Movie legends:

**Movie S1-** Three-dimensional CLSM-FISH image stacks of 72 h *T. denticola* biofilm.

**Movie S2-** Tomographic reconstruction and segmentation showing multiple protoplasts braided and enclosed within a single OM.

**Movie S3-** Tomographic reconstruction and segmentation of *T. denticola* biofilm.

**Movie S4-** Tomographic reconstruction and segmentation showing OM protrusion encasing flagellar filaments facilitating connection between *T. denticola* cells. Scale bar 100 nm.

**Movie S5-** Tomographic reconstruction and segmentation showing thin filaments emerging from the flagellar hook connected to the flagellar motor, Scale bar 100 nm.
